# Probing the Structural and Molecular Insights into Fingolimod Binding to Human Serum Albumin

**DOI:** 10.64898/2026.12.15.774166

**Authors:** Jhili Mishra, John Prakash, Jitendriya Swain

**Affiliations:** Department of Chemistry, School of Applied Sciences and Humanities, Vignan’s Foundation for Science, Technology and Research, Vadlamudi, Guntur, Andhra Pradesh 522 213, India; Department of Chemistry, School of Basic & Applied Sciences, Central University of Tamil Nadu, India

**Author notes:** **Email Id:** or.

## Abstract

Human serum albumin (HSA) is an abundant plasma protein that binds significantly with drug molecules. Overcoming the binding affinity of drugs for HSA protein represents a major challenge in targeted drug delivery and new drug molecule development. This study reports the complex nature of interaction between orally used drug molecule Fingolimod and HSA protein in buffer free-aqueous environment. Fingolimod is a well-known FDA approved drug molecule for multiple sclerosis and also an immunosuppressive drug for organ transplantation. Spectroscopies as well as imaging techniques have been used to study the microenvironmental and structural changes of HSA protein in presence of Fingolimod. Further to gain insight into the molecular level interaction between Fingolimod and the HSA protein, docking and molecular dynamics simulation experiments have been conducted. The findings demonstrate that, Fingolimod prominently interacts with HSA protein at Sudlow Site I, leading to the alternation in protein mean size and microenvironment while maintaining its native conformation without inducing denaturation. All-atom MD simulations show that the high-occupancy residues Phe228, Val235, Val216, Phe223, Val231, Ser232, Thr236, Ser220, Asp324, and Tyr332 contribute to Fingolimod binding through hydrophobic, van der Waals, electrostatic, and hydrogen-bonding interactions. Altogether, these interactions help to stabilize the association of Fingolimod with HSA. At higher concentrations (above 350 µM) Fingolimod aggregates with HSA protein to form a microsphere-like structure, which collapse in an acidic environment. This may have significant input for targeted drug release approach after validation under physiological ionic strength and plasma-like conditions.

## Introduction

Proteins are the essential component of life, carrying out a wide range of functions that keep living system working properly.^1–3^ The drug-protein interaction studies are important for the development of new drug availability, drug efficacy and drug delivery system in biological, pharmaceutical and cosmetic industries.^4,5^ Fingolimod is a well-known drug molecule for multiple sclerosis.^6^ It got FDA approval in 2010. It is a cationic amphiphilic molecule having both hydrophilic (protonated 2-amino-propane-1, 3-diol) and hydrophobic (octyl phenethyl) groups (SI Figure 1).^7^ In this work, HSA is chosen as a model protein in light of the particular interest to explore the effect of Fingolimod drug on human, especially in the pharmaceutical, biotechnology, and cosmetic industries. HSA (66.5 KD) is the most important protein in the human blood and extracellular fluids.^8^ Drug design and development heavily rely on HSA-drug binding mechanism because of the larger concentration of HSA in human blood and its strong binding affinity for small drug molecules.^9^ In aqueous solutions, it has a net negative surface charge. Only one tryptophan amino acid (Trp214) residue is present in HSA, which causes its own intrinsic fluorescence and mostly employed in drug-HSA binding research.^10^ The hydrophobic cavity of subdomain IIA contains the Sudlow’s site I, also known as the warfarin binding site of HSA.^11^ The majority of the subdomains IIA are polar, and molecules with a lipophilic structure benefit from subdomain IIA. Multiple spectroscopic techniques like UV-Visible, fluorescence, circular dichroism (CD), surface plasmon resonance (SPR) and Isothermal Titration Calorimetry (ITC) has been widely used to study HSA interaction with drug molecules.^12–15^ Out of all these techniques, fluorescence spectroscopy offer a simple and useful method of identifying a substantial alteration in the hydrophobicity and structural changes of the drug-protein complex.^16,17^ Fluorescence spectroscopy is also useful to understand the some other systems like membrane-drug interaction and membrane-salt interaction studies.^18–20^ Gholizadeh *et al.* have used molecular docking and spectroscopic methods to investigate the interaction between Fingolimod and HSA using lower concentration range of Fingolimod (10 uM-30 uM).^21^ This study shows a considerable decrease in Fingolimod solubility in PBS and other buffers. It also reports that, fatty acids and Fingolimod both bind at the same site of HSA. However, a thorough molecular level investigation and interaction of Fingolimod at post micellar concentration in a buffer-free medium is lacking in this work.

**Figure 1.**
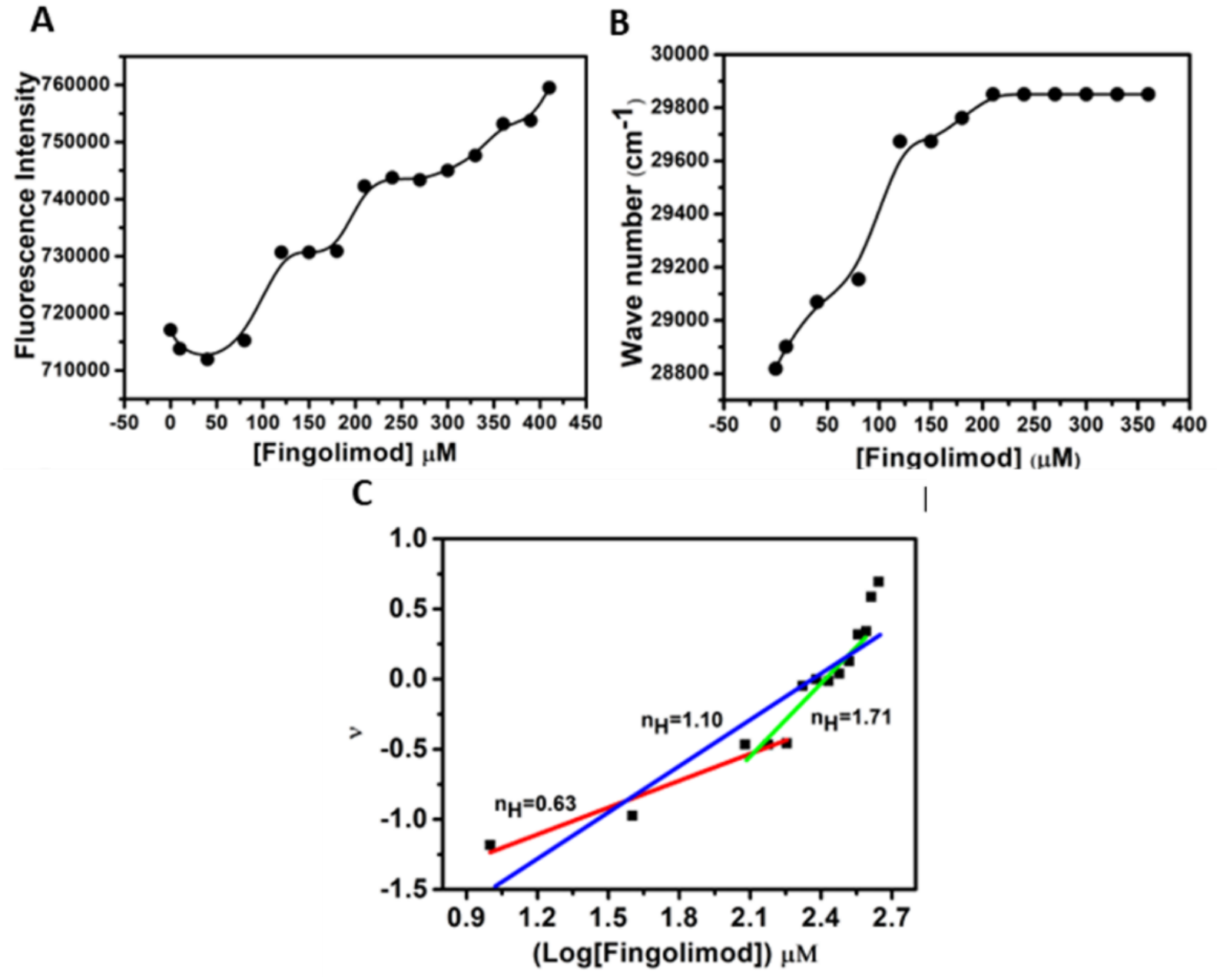
(A) Steady-state fluorescence emission spectra of the Trp214 residue of HSA recorded with increasing concentration of Fingolimod, (B) Variation in the emission maximum (*λ*_max_) expressed in wavenumber (cm⁻¹) as a function of Fingolimod concentration, (C) Hill–Scatchard analysis of the fluorescence response of Trp214 for evaluating the binding interaction and cooperativity between Fingolimod and HSA. λ_ex_ = 295 nm, [HSA] = 10 *µM*

The present piece of work reports the structural and molecular level understanding of Fingolimod interaction with HSA in buffer free-aqueous solutions using intrinsic fluorescence of tryptophan, time resolved fluorescence decay dynamic, circular dichroism (CD), dynamic light scattering (DLS) and environmental scanning electron microscopy (ESEM) together with docking and all atom molecular dynamics simulations. The different effect of Fingolimod upon binding to HSA is rationalized by considering the microenvironmental, structural and morphological changes. The present study provides new insight into the interaction of Fingolimod with HSA by identifying its stable binding site and demonstrating a concentration-dependent transition from molecular binding to higher-order Fingolimod–HSA self-association. The molecular basis of this transition is established through its correlation with the changes in Trp^214^ microenvironment, rotational dynamics, hydrodynamic size, and morphological characteristics of HSA in a salt-free aqueous environment.

## Results

### Fluorescence Investigation of Fingolimod Binding to Human Serum Albumin

The fluorescence intensity of the tryptophan (Trp ^214^) residue of the HSA protein was used to investigate the mechanism of interaction between Fingolimod and HSA. Figure 1A shows the emission behaviour of tryptophan (Trp ^214^) with increasing concentration of Fingolimod [from pre-micellar (0 to 75 uM) to post-micellar (75 uM to 350 uM) concentration range]. The emission behaviour of Trp ^214^ follows opposite trend from monomeric to micellar environment of Fingolimod which indicates that, the underlying interaction mechanism is different at two different microenvironments. There is a decrease in fluorescence intensity at premicellar range whereas it increases at post micellar range. For similar type of observation, Gholizadeh et.al have reported that due to the interaction between HSA and Fingolimod, the fluorescence intensity of tryptophan residue decreases at premicellar concentration range^21^. As Fingolimod forms micelle, the nature of interaction between protein and Fingolimod is expected to be completely different from pre micellar to post micellar range. In this study the primary focus is to understand the interaction mechanism of HSA with micellar domain of Fingolimod. A blue shift in the λ_max_ of Trp 214 has been observed from 28818 cm^-1^ (347 nm) to 29850 cm^-1^ (335 nm) (Figure 1B and SI Figure 2) which indicates the increase in hydrophobicity of the surrounding environment of Trp214 residue in Fingolimod-HSA complex. The significant blue shift in the emission maximum has been observed above the critical micellar concentrations (CMC) (75 µM) of Fingolimod.^7^ At concentration above 350 µM, visible turbidity was observed in the sample, indicating the formation of insoluble Fingolimod–HSA aggregates. This aggregation behaviour suggests that, beyond a threshold concentration, intermolecular association between drug-bound protein complexes become energetically favourable in aqueous medium.

**Figure 2.**
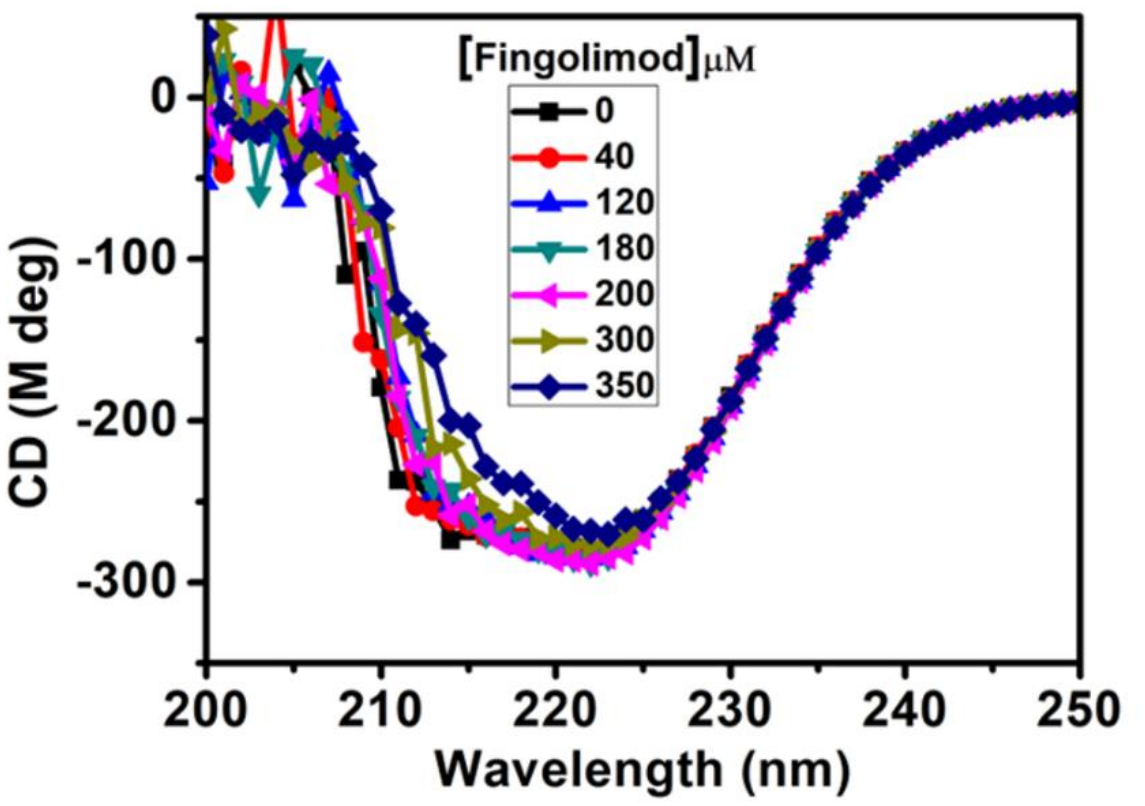
Far-UV circular dichroism (CD) spectra of HSA in the presence of increasing concentrations of Fingolimod, showing the effect of drug binding on the secondary structural organisation of HSA. [HSA] = 10 µM.

To quantitatively characterise the interaction between Fingolimod and HSA, the fluorescence binding data has been analysed using the Hill-modified Scatchard model (Figure 1C). The resulting binding profile reveals a distinct concentration-dependent cooperative interaction mechanism. Below the CMC of Fingolimod, the binding exhibits negative cooperativity with a Hill coefficient (*n_H_*) of 0.63 and an apparent association constant (*K*) of 1.3 × 10^2^M^−1^. This result suggests that moderately weak interaction between Fingolimod molecules and HSA at lower concentration. Further, at higher concentration (above CMC), it is associated with positive cooperativity of binding (n_H_ = 1.71), with an association constant value of 7.07 x 10^5^ M^-1^. A positive cooperativity (n_H_ = 1.10) with an association constant of 2.51 x 10^3^ M^-1^ is displayed over the complete concentration range (Figure 1C). This result suggests that Fingolimod has a positive cooperativity in its binding.^22,23^

### Characterization of Protein Microenvironmental States in presence of Fingolimod using Time Resolved Fluorescence

Time-resolved fluorescence anisotropy measurement has been performed to understand the rotational dynamics and local mobility of the Trp^214^ residue in the presence of Fingolimod.^24–27^ Here the anisotropy decay parameters are given in Table 1. With increasing Fingolimod concentration, the rotational correlation time of Trp^214^ progressively increases from 4.68 ns to 6.08 ns. The increase in rotational relaxation time indicates the restricted rotational mobility of tryptophan residue upon aggregates formation with Fingolimod. Such a motional restriction suggests the formation of a more rigid and compact local environment around Trp^214^ due to drug-induced aggregation or domain-specific interaction within the HSA structure. The increase in residual anisotropy further supports the existence of reduced segmental motion in the protein–drug complex. These observations are consistent with the steady-state fluorescence result, which indicates enhanced hydrophobicity and aggregation-associated structural confinement around Trp^214^.^26^

**Table 1.** Fluorescence anisotropy decay data of Trp^214^ residue with increase in concentration of Fingolimod. λ_ex_ = 295 nm, [HSA] = 10 *µM*

| [Fingolimod](uM) | Rotational correlation time, τ<sub>r</sub> (ns), (a1) | Initial anisotropy, r<sub>0</sub> | χ<sup>2</sup> |
|---|---|---|---|
| 0 | 4.6<sub>8</sub>(1) | 0.15<sub>0</sub> | 1.11 |
| 120 | 5.5<sub>0</sub>(1) | 0.15<sub>5</sub> | 1.14 |
| 210 | 6.0<sub>3</sub>(1) | 0.16<sub>6</sub> | 1.06 |
| 300 | 6.0<sub>8</sub>(1) | 0.18<sub>0</sub> | 1.05 |

Fluorescence lifetime measurement has been carried out to understand the excited state dynamics of Trp^214^ of HSA in Fingolimod solution. The corresponding lifetime decay profile has been given in SI Figure 3 and the fitted lifetime values in Table 2. Tryptophan gives two different lifetime values in aqueous environment. The shorter lifetime is ∼ 2.4 ns and the longer lifetime is ∼6.67 ns (Table 2). The population of the longer lifetime component is higher than the population of the shorter lifetime component. With increasing Fingolimod concentration, both fluorescence lifetime values decreased, with a greater decrease observed for the longer lifetime component. (Table 2). There is a redistribution of Trp^214^ residues with increase in Fingolimod concentration as observed from the variation in relative population of both the lifetime values (Table 2). This could be the possible reason for the decrease in the individual lifetime values and also the average lifetime value of Trp^214^ in Fingolimod solution (Table 2). Fingolimod forms micelles at concentrations of 75 µM or higher.^7^ These micelles may have regions with different polarities, which can alter the local environment around Trp214 and may contribute to its redistribution in the aggregate state.

**Figure 3.**
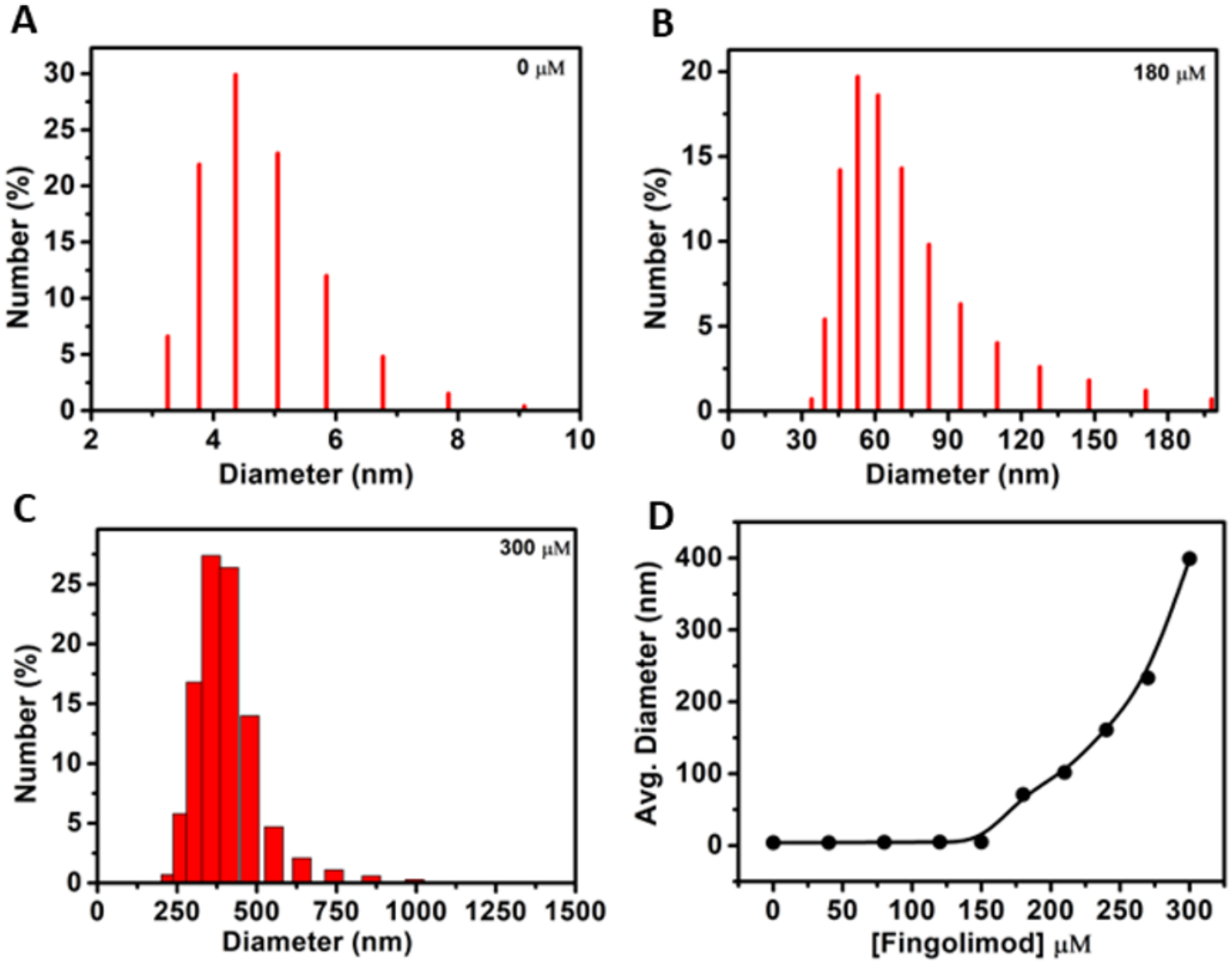
(A–C) Dynamic light scattering (DLS) size-distribution histograms showing the variation in hydrodynamic diameter of HSA upon increasing Fingolimod concentration. (D) Dependence of the average hydrodynamic diameter of HSA on Fingolimod concentration, illustrating the formation of higher-order Fingolimod–HSA aggregates above the CMC of Fingolimod. Experimental condition: [HSA] = 10 µM

**Table 2:** Fluorescence lifetime data of Trp^214^ residue with increasing concentration of Fingolimod. λ_ex_ = 295 nm, [HSA] = 10 *µM*, (Channels = 0.11ns/channel)

| **[Fingolimod] µM** | **τ<sub>s</sub> (ns)(α<sub>1</sub>)** | **τ<sub>l</sub> (ns)(α<sub>2</sub>)** | **τ<sub>avg</sub> (ns)** | **χ<sup>2</sup>** |
|---|---|---|---|---|
| 0 | 2.4<sub>0</sub> (0.34) | 6.6<sub>7</sub> (0.66) | 5.21 | 1.24 |
| 10 | 2.3<sub>2</sub> (0.37) | 6.6<sub>0</sub> (0.63) | 5.01 | 1.32 |
| 40 | 2.3<sub>5</sub> (0.40) | 6.3<sub>4</sub>(0.60) | 4.74 | 1.14 |
| 80 | 2.3<sub>9</sub> (0.44) | 6.0<sub>5</sub>(0.56) | 4.43 | 1.15 |
| 120 | 2.42 (0.47) | 5.95(0.53) | 4.29 | 1.19 |
| 150 | 2.30(0.46) | 5.77(0.54) | 4.17 | 1.19 |
| 180` | 2.27 (0.45) | 5.62 (0.55) | 4.11 | 1.25 |
| 210 | 2.25 (0.45) | 5.55(0.55) | 4.06 | 1.20 |
| 240 | 2.1<sub>6</sub> (0.46) | 5.5<sub>1</sub>(0.54) | 3.96 | 1.12 |
| 270 | 2.17 (0.47) | 5.51(0.53) | 3.94 | 1.10 |
| 300 | 2.15 (0.47) | 5.46(0.53) | 3.90 | 1.16 |
| 360 | 2.12(0.48) | 5.46 (0.52) | 3.85 | 1.30 |

### Circular Dichroism Study

To confirm the structural and conformational changes induced by Fingolimod molecule, we have performed CD spectral studies of HSA in presence of Fingolimod. CD spectra (Figure 2) show two minima at 210 nm and 222 nm, which are the representative peaks of the α-helical structure of protein, contributed to π→π* and n→π* electron transfer of peptide bond ^8,10,28^. The nearly negligible changes have been observed at 222 nm, demonstrate that Fingolimod has insignificant effect on the HSA secondary structure (Figure 2). The examination of ellipticities at 222 nm reveals consistency up to 300 µM (Figure 2). At above 300 µM there is a slight shift in the ellipticities at 222 nm. The slight shift in ellipticities at higher concentrations is possibly due to the formation of the HSA-Fingolimod complex aggregates system.

## Dynamic Light Scattering Study

Since the original structural state of HSA protein remains unchanged, it is important to understand the effect of Fingolimod on the size and morphology of HSA protein. The hydrodynamic radius for HSA protein in their native state is in the range of 4-6 nm whereas it increases with increase in the concentration of Fingolimod (Figure 3 (A-D), SI Figure 4). Similar type of reports also available in literature when protein molecule is treated with nanoparticles and surfactant molecules.^28–32^ The PDI value of the experimental solution has been reported as 0.05, 0.16 and 0.32 for 0 uM, 180 uM and 300 uM of Fingolimod along with 10 uM of HSA. PDI value of 0.05-0.1 indicates a monodisperse solution, whereas PDI value of 0.32 indicates for an aggregates system.^33^A sharp increase in average diameter of protein from 5 nm to 70 nm above the CMC of Fingolimod observed from Figure 3D, suggests the formation of aggregate complex within the HSA protein. The apparently different responses from CD and DLS are plausible because CD primarily reports changes in the overall secondary structural composition, whereas DLS is sensitive to changes in hydrodynamic dimensions and intermolecular association. A similar observation has been reported for a thermally stressed monoclonal antibody, where CD shows no detectable changes in secondary or tertiary structure, whereas DLS reveals an increase in hydrodynamic radius.^34^

**Figure 4.**
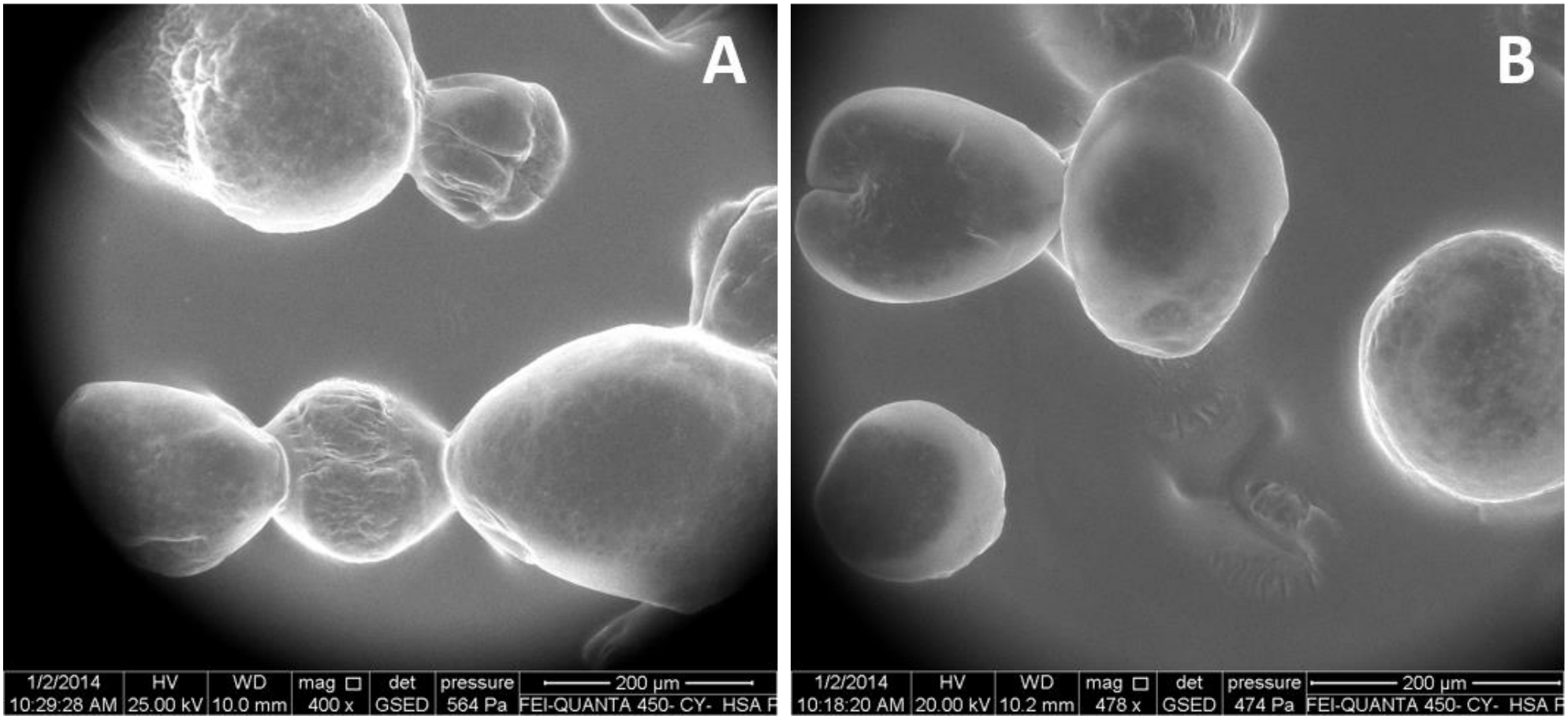
**(A, B)** Environmental scanning electron microscopy (ESEM) images of Fingolimod–HSA microsphere-like aggregates formed in aqueous medium, showing compact spherical morphology with rough surface topology. Experimental conditions: [HSA] = 10 µM and [Fingolimod] = 410 µM.

## Morphological Characterisation of Fingolimod–HSA Aggregates by ESEM

ESEM, a type of scanning electron microscopy, enables to capture the image of hydrated samples in their natural state.^35–37^ The ESEM image of insoluble complex aggregates of Fingolimod and HSA proteins is shown in Figure 4A-4B. SEM images demonstrate that the insoluble HSA-Fingolimod aggregate to form microsphere-like shape. The surface morphology of microspheres shows the creation of a dense, rough, spherical surface as observed from Figure 4 and SI Figure 5.

**Figure 5:**
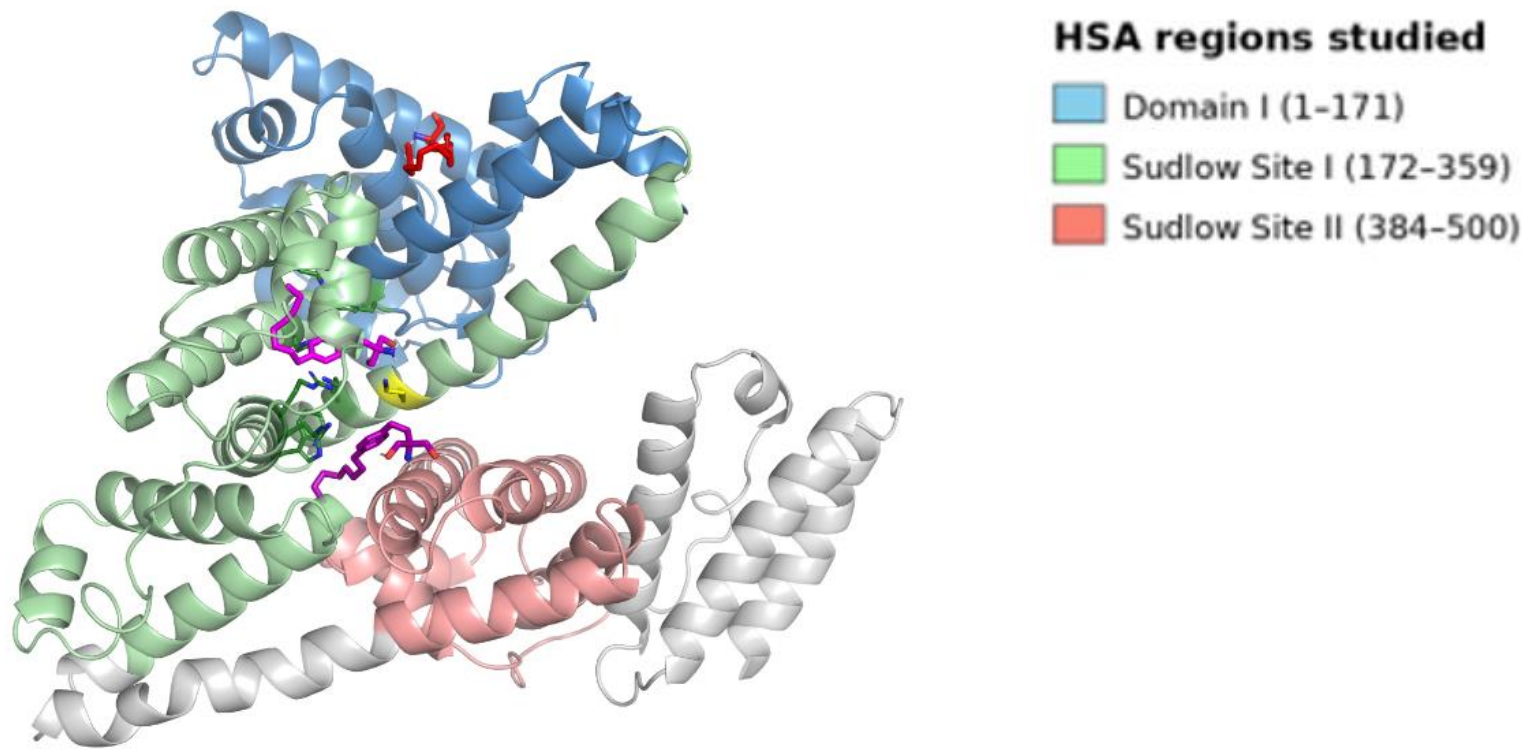
Molecular Docking image of Fingolimod in different site of HSA

## Site-Specific Binding of Fingolimod to HSA Using Molecular Docking

Variation in fluorescence spectroscopy parameters like fluorescence intensity, fluorescence lifetime values and fluorescence anisotropy value of Trp^214^ residues present in hydrophobic cavity of subdomain IIA suggest that Fingolimod interacts with HSA and modifies its surrounding environment. HSA contains several drug binding sites. To identify the specific binding site and residues involved in Fingolimod binding, we have investigated their interaction at the molecular level using molecular docking and all-atom molecular dynamics simulations.

Initially molecular docking study has been done to investigate the potential interaction of Fingolimod with HSA and to identify its preferred binding region. Initial docking study indicates that Fingolimod can access multiple regions of HSA, so focused docking study has been carried out at Sudlow Site I (residues 172–359), Sudlow Site II (residues 384–500), and an exploratory region within Domain I (residues 1–171) (Figure 5). Three independent docking calculations have been performed for each region. Sudlow Site I exhibits the most favourable mean docking score (−7.329 ± 0.126 kcal mol⁻¹), followed by the Domain I region (−6.405 ± 0.052 kcal mol⁻¹) and Sudlow Site II (−6.292 ± 0.062 kcal mol⁻¹) (Table 3). Thus, under the docking protocol followed, Sudlow Site I has been predicted to provide the most favourable binding environment for protonated Fingolimod. The relatively small standard deviations across the independent calculations indicate good consistency of the docking scores.

**Table 3:** Identification of the Preferred Binding Site of Fingolimod in HSA by Molecular Docking.

| **HSA binding region** | **HSA subdomain / site** | **Mean docking score ± SD (kcal mol<sup>−1</sup>)** |
|---|---|---|
| Site I | Subdomain IIA / Sudlow Site I | **−7.329 ± 0.126** |
| Site II | Subdomain IIIA / Sudlow Site II | −6.292 ± 0.062 |
| Domain I | Domain I (exploratory region) | −6.405 ± 0.052 |

## Mechanism of Interactions of HSA with Fingolimod from All Atom MD Simulations

To further investigate the molecular mechanism and conformational stability of the predicted Fingolimod–HSA interaction, all-atom MD simulations have been performed using the most favourable HSA Site I binding region identified from the docking analysis. This approach enabled us to assess the dynamic behaviour of the docked complex and to characterize the persistence and stability of ligand–residue interactions beyond the static docking poses.

First, we have optimized the structure of the isolated Site I (188 residue) construct (HSA residues 172–359) using AlphaFold2 for molecular dynamics simulations (Figure 6). Alphafold2 yields a deep multiple sequence alignment across the length. All five AlphaFold2 models show a similar overall structure. The predicted confidence (pLDDT) is above 85 for most of the construct and above 95 in the central region. Lower confidence is observed mainly at the N-terminus and around residue 110, where the pLDDT decreases to about 80–90 (SI Figure 7). The PAE matrices of all five ranked models show consistently minimal error across the entire construct, indicating a single connected structure without any separate folding domains (SI Figures 8 and 9). These metrics indicate that the Site I fragment folds as a single, well-resolved structural unit independent of the remainder of the HSA chain, supporting its use as a standalone model for atomistic simulation.

**Figure 6:**
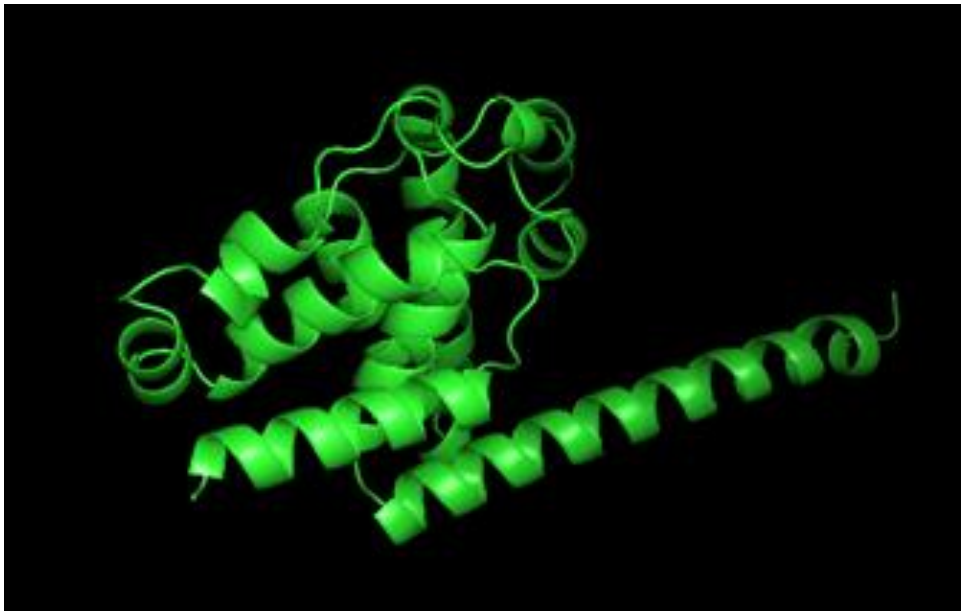
AlphaFold2-optimized structure (top-ranked model) of the isolated HSA Site I domain (residues 172–359) used as the starting structure for all-atom MD simulation

**Figure 7:**
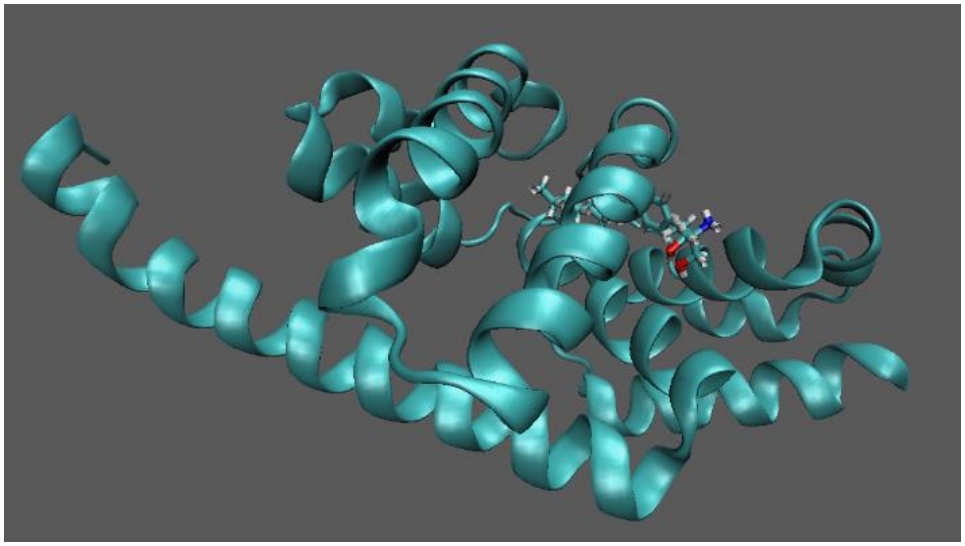
All atom simulations image of Fingolimod in HSA Site I

**Figure 8.**
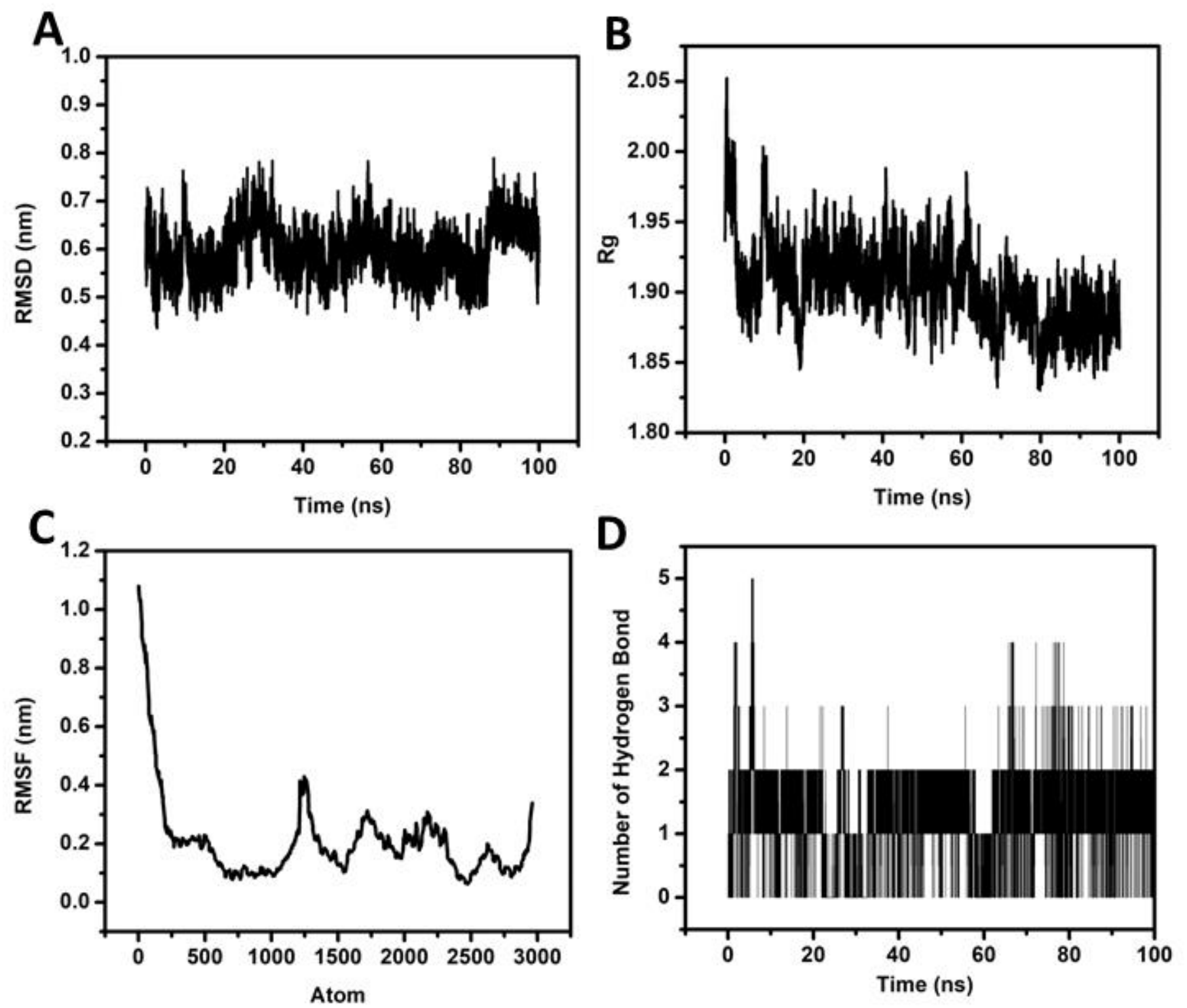
(A) Backbone RMSD of the HSA Site I domain over a 100 ns all-atom MD simulation with Fingolimod, (B) Radius of gyration (Rg) of the Site I domain (C) Per-atom RMSF of the Site I domain (D) Number of hydrogen bonds between Fingolimod and the HSA Site I domain over the 100 ns MD trajectory

**Figure 9.**
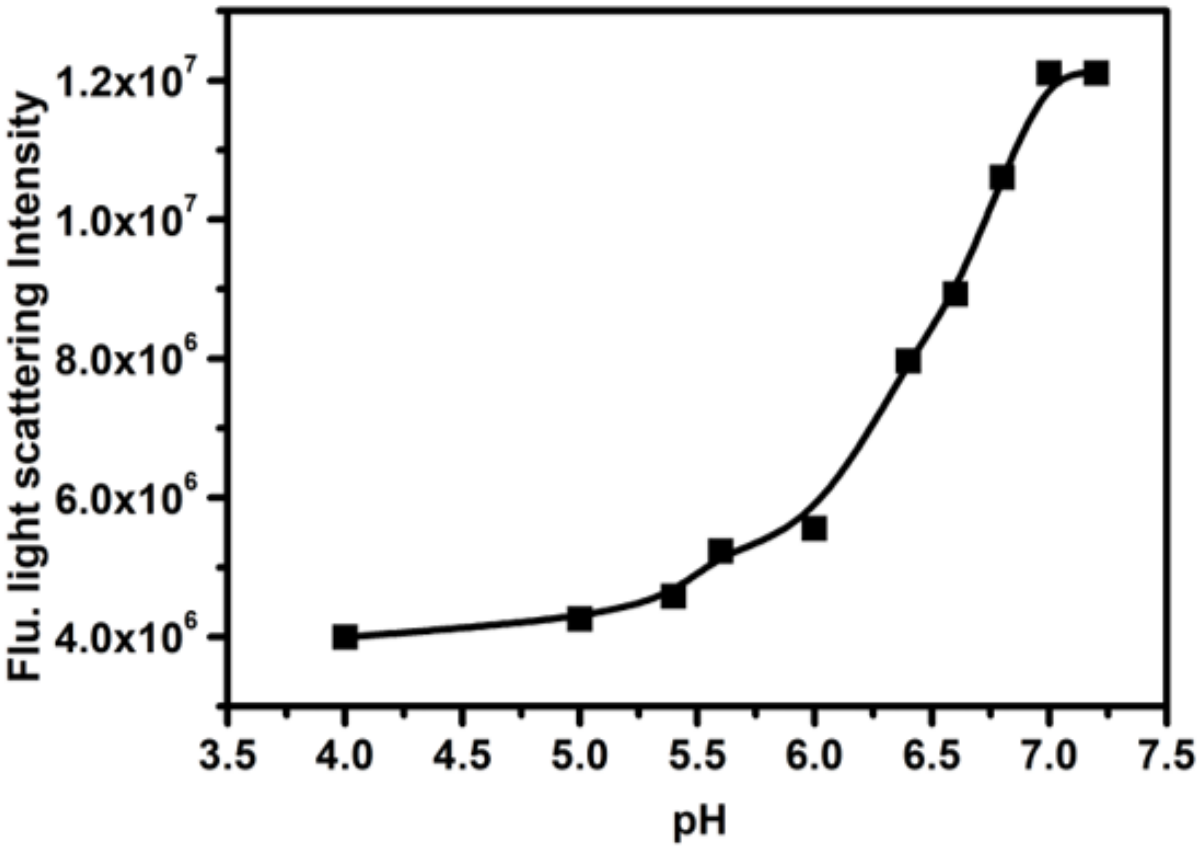
Variation in Rayleigh light scattering intensity of Fingolimod–HSA microspheres as a function of pH, demonstrating the pH-responsive stability and disassembly behaviour of the aggregates. Experimental conditions: [HSA] = 10 µM and [Fingolimod] = 410 µM.

Top-ranked construct was used for all atom MD simulations of HSA with Fingolimod (Figure 7). The backbone RMSD of the optimized Site I domain during the 100 ns all-atom MD simulation with Fingolimod is shown in Figure 8A. The backbone RMSD of the Site I domain remains mostly stable between 0.5 and 0.65 nm. The small change in RMSD value suggests minor conformational adjustments or repacking.

Figure 8B shows that the radius of gyration (Rg) which decreases from 2.00–2.05 nm to a stable range of 1.85–1.93 nm within the first 20 ns and remains stable for the rest of the simulation. This initial variation reflects relaxation of HSA Site I in the absence of explicit solvent and ligand into an equilibrated, solvated conformation, after which the domain maintains a stable overall size and did not undergo large-scale unfolding over the simulated timescale. Figure 8C shows plot for the per-atom RMSF (Mean Residue Fluctuations) analysis. RMSF value suggests that flexibility was highly non-uniform across the domain. The N-terminal region of the construct displays pronounced mobility, with RMSF values reaching from 1.0–1.1 nm before rapidly decaying over the first few hundred atoms of the structure. Across the remainder of the domain, RMSF values are significantly lower (generally 0.1–0.3 nm), consistent with a well-packed, predominantly helical core. Two regions show higher flexibility, with RMSF values of 0.3–0.4 nm, around atom indices 1,200 and 1,700–2,200, likely corresponding to loop regions between helices. Also, a lower fluctuation (RMSF ≈ 0.1 nm) has been observed around atom indices 2,300–2,500. Figure 8D shows the number of hydrogen bonds form between Fingolimod and the Site I domain. The hydrogen bond fluctuated between 0 and 5 over the course of the simulation, with 2–3 hydrogen bonds present for the majority of the trajectory.

The analysis for the Fingolimod–HSA Site I protein contact occupancy across the trajectory given in Table 4. The most persistently engage residues are Phe228 (99.0% occupancy), Val235 (97.2%), Val216 (96.9%), Phe223 (93.7%) and Val231 (93.5%), each in contact with Fingolimod for the great majority of the trajectory and at short mean heavy-atom distances (3.4–3.7 Å). These hydrophobic and aromatic residues mainly form van der Waals and π-mediated interactions (3.4–3.7 Å), creating a stable binding pocket for the alkyl chain and phenyl ring of Fingolimod. A second tier of moderately high-occupancy contacts include Ser232 (86.4%), Thr236 (86.3%), Ser220 (84.1%), Asp324 (81.3%) and Tyr332 (77.0%).

**Table 4:** Fingolimod–HSA Site I protein contact occupancy across the trajectory.

| **Residue (construct)** | **Residue (HSA)** | **Type** | **Occupancy (%)** | **Mean distance (Å)** | **Minimum distance (Å)** |
|---|---|---|---|---|---|
| **57** | **228** | **PHE** | **99.01** | **3.421** | **2.861** |
| **64** | **235** | **VAL** | **97.21** | **3.658** | **2.957** |
| **45** | **216** | **VAL** | **96.95** | **3.596** | **2.885** |
| **52** | **223** | **PHE** | **93.69** | **3.696** | **3.097** |
| **60** | **231** | **VAL** | **93.54** | **3.643** | **2.909** |
| **61** | **232** | **SER** | **86.39** | **3.446** | **2.614** |
| **65** | **236** | **THR** | **86.26** | **3.363** | **2.540** |
| **49** | **220** | **SER** | **84.09** | **3.727** | **2.917** |
| **153** | **324** | **ASP** | **81.34** | **3.655** | **2.523** |
| **161** | **332** | **TYR** | **76.99** | **3.836** | **3.166** |
| 48 | 219 | LEU | 66.34 | 3.898 | 3.027 |
| 55 | 226 | ALA | 62.39 | 3.952 | 3.164 |
| 93 | 264 | ILE | 57.57 | 3.998 | 3.216 |
| 154 | 325 | VAL | 49.43 | 4.053 | 2.526 |
| 100 | 271 | ILE | 44.82 | 4.092 | 3.261 |
| 157 | 328 | GLY | 44.37 | 4.133 | 3.016 |
| 41 | 212 | LYS | 42.67 | 4.440 | 2.682 |
| 67 | 238 | LEU | 35.08 | 4.312 | 3.162 |
| 63 | 234 | LEU | 30.38 | 4.485 | 3.147 |

These are likely to engages the polar headgroup via hydrogen bonding, with Asp324 the most probable candidate for a stabilizing salt-bridge/H-bond interaction with the protonated amine of Fingolimod. Additional residues Leu219, Ala226, Ile264, Val325, Ile271, Gly328, Lys212, Leu238 and Leu234 show intermediate occupancy (30–66%).

## pH-Dependent Stability of Fingolimod–HSA Microspheres: Potential Applications in Drug Delivery

Fingolimod is an orally used amphiphilic drug molecule which is partially soluble in water. So, it is expected that, the formation of Fingolimod-HSA protein microsphere could be useful for the delivery of partially water-soluble drug like Fingolimod. Figure 9 shows the fluorescence Rayleigh light scattering data of Fingolimod-HSA protein microspheres (SI Figure 6) with variation in pH. The Fingolimod-HSA protein microspheres are stable at neutral pH. Microspheres completely dissolve when the pH falls below 5, possibly due to the expansion of the HSA protein structure.^26^ The pH-responsive behaviour of the microspheres may arise from protonation-induced alteration of electrostatic interactions and conformational expansion of HSA structure under acidic conditions. Such environmentally responsive disassembly behaviour suggests the possible utility of Fingolimod–HSA aggregates as pH-sensitive drug delivery systems.

## Discussion

The complex mechanism of interactions between Fingolimod and HSA protein has been investigated using the intrinsic fluorescence properties of protein. Upon gradual addition of Fingolimod after CMC, an increase in fluorescence intensity along with a blue shift in the emission maximum (λ_max_) has been observed. This behaviour indicates that the binding of Fingolimod alters the polarity and hydrophobicity of the microenvironment surrounding the Trp^214^. A blue shift in fluorescence emission corresponds to an increase in the energy gap between the excited and ground states of the chromophore, which typically occurs when the polarity of its local environment decreases. The hydrophobicity at the surrounding environment of HSA increases upon addition of critical micellar concentrations of Fingolimod as observed from the significant shift in emission maxima of tryptophan residue (Trp^214^). Every change in the HSA protein microenvironment results in the changes in Trp^214^ fluorescence intensity, as shown in Figure 1(A, B), two distinct microenvironments were identified around Trp^214^. The first one, centred at 29,000 cm⁻¹ (344 nm), represents the native state of HSA, while the second one, centred at 29,850 cm⁻¹ (335 nm), corresponds to the Fingolimod–HSA complex. Therefore, the blue shift to 335 nm shows that the local hydrophobicity around Trp^214^ is increased by Fingolimod binding.

The above observations suggest a possible mechanism of interaction between Fingolimod and HSA protein. The protonated amino group of Fingolimod interact electrostatically with the negatively charged surface residues of HSA, whereas its non-polar acyl chain tail interacts with the hydrophobic region surrounding Trp^214^.This results in the formation of complex aggregate system between HSA and Fingolimod.

The fluorescence data fitted to the Hill equation reveals that, increasing Fingolimod concentration significantly enhances the cooperativity coefficient (n_H_) from 0.63 to 1.71 (Figure 1C), indicating positive cooperative binding behaviour. This result implies that beyond the CMC of Fingolimod, the molecules tend to self-associate and bind more strongly to HAS.^35^ Further, fluorescence anisotropy decay measurements have been performed to get more insight into the microenvironmental changes and molecular dynamics involved in this interaction. The anisotropic decay of Trp^214^ shows motional restrictions upon Fingolimod binding, which suggest the formation of more rigid and compact local structure within the HSA–Fingolimod complex (Table1).

There is no sign of conformational rearrangement and protein denaturation as confirmed from the CD results. However, DLS study supports the formation of higher-order aggregates above CMC of Fingolimod by demonstrating a gradual increase in the average hydrodynamic diameter and increase in PDI value with increase in drug concentration.

The ESEM images show the formation of microsphere-like aggregate, which comprises of Fingolimod (410 µM) and HSA (10 µM). These microspheres are hydrophobic, compact, and rough at the surface. Additionally, with variation in pH, these microspheres collapse in acidic environments as concluded from the light scattering data. The pH responsive behaviour of these microspheres could be helpful for drug delivery application. The versatile aggregation behaviour of Fingolimod–HSA complexes with variation in pH, may have significance for targeted release approach in the treatment of multiple sclerosis and other diseases after validation under physiological ionic strength and plasma-like conditions.

Further to verify the possible molecular mechanism of interactions between Fingolimod and HSA protein, we have done a molecular docking study which provides an ensemble-based characterization of Fingolimod recognition by HSA. Rather than relying exclusively on a single top-ranked docking pose, site specific HSA regions have been investigated using independent docking calculations. Among the three investigated regions, Site I produced the most favourable mean docking score −7.329 ± 0.126. The molecular docking results suggest that Site I is the most favourable region within the computational docking framework used in this study (Table 3). To further investigate the molecular basis and conformational stability of the predicted Fingolimod–HSA interaction, all-atom MD simulations have been subsequently performed using the most favourable HSA Site I binding region, which is identified from the docking analysis. The MD results provide a dynamic structural basis for the docking predictions and indicate that Fingolimod remains stably accommodated within the HSA Site I binding pocket throughout the simulation. The very high occupancy of hydrophobic and aromatic residues such as Phe228, Val235, Val216, Phe223, and Val231 suggests that van der Waals and hydrophobic interactions form the principal structural framework for recognition of the hydrophobic portions of Fingolimod. In addition, the persistent contacts of Ser232, Thr236, Ser220, Asp324, and Tyr332 indicate that polar interactions contribute to positioning and stabilization of the ligand, with Asp324 potentially providing an important electrostatic/hydrogen-bonding interaction with the protonated amine of Fingolimod. Overall, the MD trajectory supports a multiresidue binding mechanism dominated by persistent hydrophobic contacts and complemented by polar/electrostatic interactions. Overall, the docking and MD simulation results are in good agreement with our experimental findings and provide a molecular explanation for the observed Fingolimod–HSA interactions. The simulations suggest that hydrophobic interactions help to hold Fingolimod molecules within the HSA binding pocket, while electrostatic and polar interactions further stabilize the complex. The combined contribution of these interactions could promote Fingolimod association with HSA and facilitate subsequent intermolecular interactions, which may lead to the aggregation and microsphere formation. Thus, our computational and experimental results together indicate that both hydrophobic and electrostatic interactions are important in driving the association and higher-order assembly of the Fingolimod–HSA system.

## Conclusion

In summary, we have used fluorescence techniques, CD, DLS, ESEM and computational study to present the structural level as well as molecular level understanding of the interaction between Fingolimod and HSA protein in aqueous solution without the presence of any buffer agent or charged particles. Fingolimod prominently interacts with HSA protein at Sudlow Site I. All-atom MD simulations show that the high-occupancy residues Phe228, Val235, Val216, Phe223, Val231, Ser232, Thr236, Ser220, Asp324, and Tyr332 contribute to Fingolimod binding through hydrophobic, van der Waals, electrostatic, and hydrogen-bonding interactions. Together, these interactions help to stabilize the association of Fingolimod with HSA. The possible hydrophobic and electrostatic interaction of Fingolimod with HSA protein at binding Site I significantly affects the average diameter of the protein and its microenvironment without resulting in denaturation. Microsphere-like structures are formed when Fingolimod aggregates with HSA protein at concentration greater than 350 µM. To fully understand the potential application in drug formulations and release implications, more research need be done.

## Acknowledgment

We thank Prof. Ashok Kumar Mishra for his suggestion and valuable discussion.

## Experimental Materials and General Methods

### Materials

Human serum albumin (HSA) and Fingolimod hydrochloride were purchased from Sigma-Aldrich (Bangalore, India) and used without further purification. Ultrapure Milli-Q water (resistivity 18.2 MΩ cm, pH 5.9) was used throughout all experiments. Dilute acidic solutions were prepared using analytical-grade hydrochloric acid (HCl). All stock and working solutions were freshly prepared prior to measurements.

### Steady-State Fluorescence Measurements

Steady-state fluorescence emission and fluorescence anisotropy measurements were carried out using a FluoroMax-4 spectrofluorometer (Horiba Scientific). Intrinsic fluorescence measurements of HSA were performed by selectively exciting the Trp214 residue at 295 nm. Emission spectra were recorded under identical instrumental conditions for all samples. All fluorescence measurements were conducted at room temperature using quartz cuvettes of 1 cm optical path length. Right-angle Rayleigh light scattering measurements were performed using the FluoroMax-4 spectrofluorometer to evaluate the pH-responsive stability of Fingolimod–HSA microsphere. Scattering intensity measurements were recorded at 500 nm under identical instrumental conditions for all samples.

### Time-Resolved Fluorescence and Anisotropy Decay Measurements

Fluorescence lifetime and time-resolved fluorescence anisotropy decay measurements were performed using a Horiba Jobin Yvon time-correlated single-photon counting (TCSPC) system. A 295 nm nano-LED source was used for excitation with a pulse repetition rate of 1 MHz. The detector response time was maintained below 1 ns. The instrument response function (IRF) was obtained using Ludox AS-40 colloidal silica as the scattering standard. Fluorescence decay profiles were analysed using IBH DAS6 analysis software. The quality of fitting was evaluated from the reduced chi-square (χ²) values and the random distribution of residuals. A χ² value in the range of 0.99–1.22 with symmetrically distributed residuals was considered indicative of satisfactory fitting.

The average fluorescence lifetime (*τ*_avg_) was calculated using:

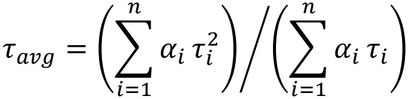

where *τ_i_*represents the individual lifetime component and *α_i_*corresponds to its associated amplitude.

### Dynamic Light Scattering (DLS) Measurement

Dynamic light scattering measurements were performed using a Malvern Zetasizer Nano series instrument equipped with a 632.8 nm He–Ne laser source. Measurements were carried out at a scattering angle of 90° using quartz cuvettes with a path length of 1 cm. The hydrodynamic diameter distributions of HSA and Fingolimod–HSA complexes were determined under identical experimental conditions at room temperature.

### Environmental Scanning Electron Microscopy (ESEM)

The morphology of the Fingolimod–HSA aggregates were investigated using a Quanta 450 Environmental Scanning Electron Microscope (ESEM). Imaging was performed under low-vacuum conditions at a chamber pressure of 4 Torr. The accelerating voltage was maintained at 25 kV with a working distance ranging from 5 to 10 mm. The ESEM technique enabled visualisation of the hydrated aggregate structures with minimal sample preparation.

### Binding Analysis and Hill–Scatchard Treatment

The binding interaction between Fingolimod and HSA was analysed using the Hill-modified Scatchard equation to determine the apparent association constant and cooperativity coefficient:

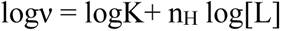

where *K* represents the apparent association constant, *n_H_*is the Hill cooperativity coefficient, and [*L*] denotes the ligand concentration. The binding parameter *ν* was calculated using:

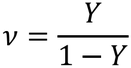

With

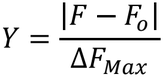

where *F*and *F*_0_correspond to the fluorescence intensities in the presence and absence of Fingolimod, respectively, and Δ*F_max_* represents the maximum fluorescence change.

### Preparation of HSA Structure for Molecular Docking

The three-dimensional structure of human serum albumin (HSA) was obtained from the Protein Data Bank (PDB ID: 1BM0). The HSA molecular docking structure was prepared by removing water molecules and other non-relevant solvent molecules. The prepared HSA structure was subsequently converted into the PDBQT format required for AutoDock Vina docking calculations workflow. Appropriate atom types and partial charges were assigned during receptor preparation.

### Preparation of the Fingolimod Structure for Molecular Docking

The Fingolimod 3D structure obtained from PubChem was used for molecular docking. The ligand was converted into PDBQT format with the appropriate atom types, partial charges and rotatable-bond definitions.

### Molecular Docking Study

Molecular docking study was performed using AutoDock Vina version 1.2.5. Initial whole-protein docking was performed to evaluate the general binding behaviour of Fingolimod on HSA. Focused docking was subsequently performed independently for Site I (residues 172– 359), Site II (residues 384–500), and the Domain I region (residues 1–171). For each binding region, three independent docking calculations were performed using different random seeds. The docking search space was defined as a cubic region surrounding the selected binding site. For the focused docking calculations, a 26 A^0^ × 26 A^0^ × 26 A^0^ search box was initially used. The best docking score from 3 independent replicate was used to calculate the mean docking score and standard deviation for each binding region.

### AlphaFold2 Structure Prediction and Model Optimization

For all-atom characterization, an isolated Site I construct spanning the wider range of HSA residues 172–359 (188 residues) was excised from the full-length HSA sequence and used as the input for structure prediction and MD.

A 188-residue fragment corresponding to the selected Site I region of HSA was used for structure prediction prior to molecular dynamics simulations. The amino-acid sequence was submitted to ColabFold v1.6.3 using the AlphaFold2 prediction workflow. Multiple sequence alignment (MSA) was generated automatically for the query sequence and used as the sequence-evolutionary input for structure prediction.

Five structural models were generated by the AlphaFold2 workflow and ranked according to their predicted structural confidence. Model quality was assessed using the predicted local distance difference test (pLDDT) scores and predicted aligned error (PAE) plots. The pLDDT values were used to evaluate residue-level confidence, whereas the PAE matrices were examined to assess the predicted relative positioning of different regions within the modeled fragment. The highest-ranked model (rank 1), which showed the most favourable overall confidence profile, was selected as the starting structure for subsequent all-atom molecular dynamics simulations.

### System Preparation for All-Atom Molecular Dynamics (MD)

The AlphaFold2-optimized HSA Site I structure was used as the receptor for an all-atom MD simulation in complex with Fingolimod. The HSA Site I topology was generated using GROMACS with the CHARMM27 all-atom force field, including the CMAP correction, and the TIP3P water model was used to represent the aqueous environment.

The molecular structure of Fingolimod was prepared separately and its ligand parameters were generated using the SwissParam server. The resulting ligand topology was incorporated into the HSA Site I topology. Fingolimod was placed in the binding region using the docking-derived pose, and the resulting HSA Site I–Fingolimod complex was used as the starting structure for the MD simulations.

The complex was placed in a dodecahedral simulation box, maintaining a minimum distance of 1.0 nm between the solute and the box boundary. The box was subsequently filled with water, and ions were added to neutralize the system. NaCl was added to obtain a physiological ionic concentration of 0.15 M. Before starting the actual simulation, the system was energy-minimized to remove unfavourable atomic contacts introduced during complex construction and solvation.

The minimized system was then equilibrated in two successive stages. First, an NVT equilibration (parameter file attached in SI) was performed to stabilize the temperature, followed by NPT equilibration (parameter file attached in SI) to allow the density and dimensions of the simulation box to reach equilibrium. During the initial equilibration, positional restraints were applied to Fingolimod so that the ligand remained close to the docked binding region while the surrounding protein and solvent environment relaxed. The equilibrated structure obtained after the NPT stage was subsequently used for the production simulation.

### Production of MD Simulation

After completion of the equilibration stages, the HSA Site I–Fingolimod complex was subjected to production MD simulation using GROMACS (parameter file attached in SI). The final configuration and checkpoint file from the NPT stage were used to initiate the production run. Unlike the restrained equilibration stage, the ligand was allowed to move freely during production MD, enabling the Fingolimod molecule to adjust its position and orientation in response to the surrounding HSA residues.

The trajectory generated during the production simulation was used to examine the behaviour of the protein–ligand complex over time. Periodic-boundary effects were corrected during trajectory processing, and the trajectory was appropriately fitted before carrying out structural and interaction analyses. The production trajectory therefore provided a dynamic view of the Fingolimod binding mode rather than relying solely on the static docking structure.

### Trajectory Analysis

The production trajectory was analysed to characterize the conformational stability of the Site I domain and the dynamics of its interaction with Fingolimod. Protein backbone root-mean-square deviation (RMSD) relative to the initial (post-equilibration) structure and the radius of gyration (Rg) of the protein were computed over the full 100 ns trajectory to assess global structural stability and compaction, respectively. Per-atom root-mean-square fluctuation (RMSF) was calculated to identify locally flexible and rigid regions of the domain. The number of hydrogen bonds formed between Fingolimod and the protein was monitored throughout the trajectory using standard donor–acceptor geometric criteria.

A residue-wise interaction profile between Fingolimod and the Site I domain was additionally computed across the trajectory. A protein residue was considered in contact with Fingolimod in a given trajectory frame when the minimum distance between a non-hydrogen atom of the ligand and a non-hydrogen atom of that residue fell below a defined cutoff *≤4.0 Å*; for each contacting residue, the percentage of trajectory frames in contact (occupancy), together with the mean and minimum heavy-atom distance to Fingolimod over the trajectory, were reported.

