## Supporting Information for "Probing the Structural and Molecular Insights into Fingolimod Binding to Human Serum Albumin"

**Email Id:** *jitendriyas4@gmail.com* *or* *drjs_chmstry@vignan.ac.in*


**SI Figure 1.** Molecular Structure of Fingolimod.

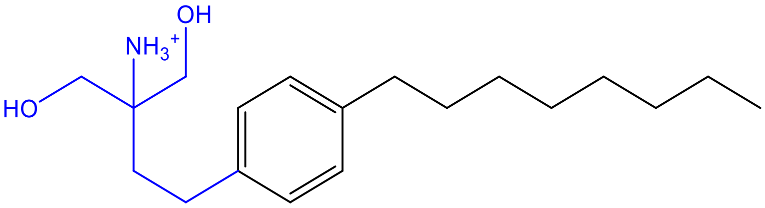


**SI Figure 2.** Plot of normalized fluorescence spectra of Tryptophan in HSA protein with increase in concentration of Fingolimod. There is a blue shift in the emission maximum of tryptophan, with increase in fingolimod concentration, [HSA] = 10 $\mu M$

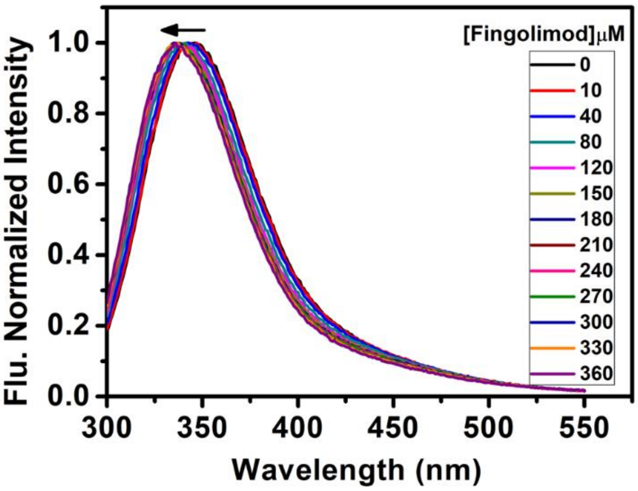

**SI Figure 3.** Fluorescence lifetime decay profile of tryptophan in HSA protein with increasing concentration of Fingolimod. ($\lambda_{ex}$ = 295 nm), [HSA] = 10 $\mu M$, (Channels = 0.11ns/chan.).

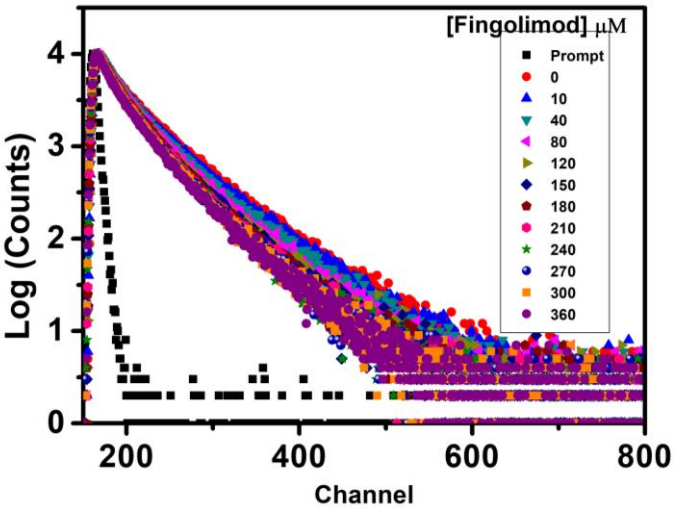

**SI Figure 4.** Dynamic light scattering histogram plots for the variation in average diameter of HSA with different concentration of Fingolimod.

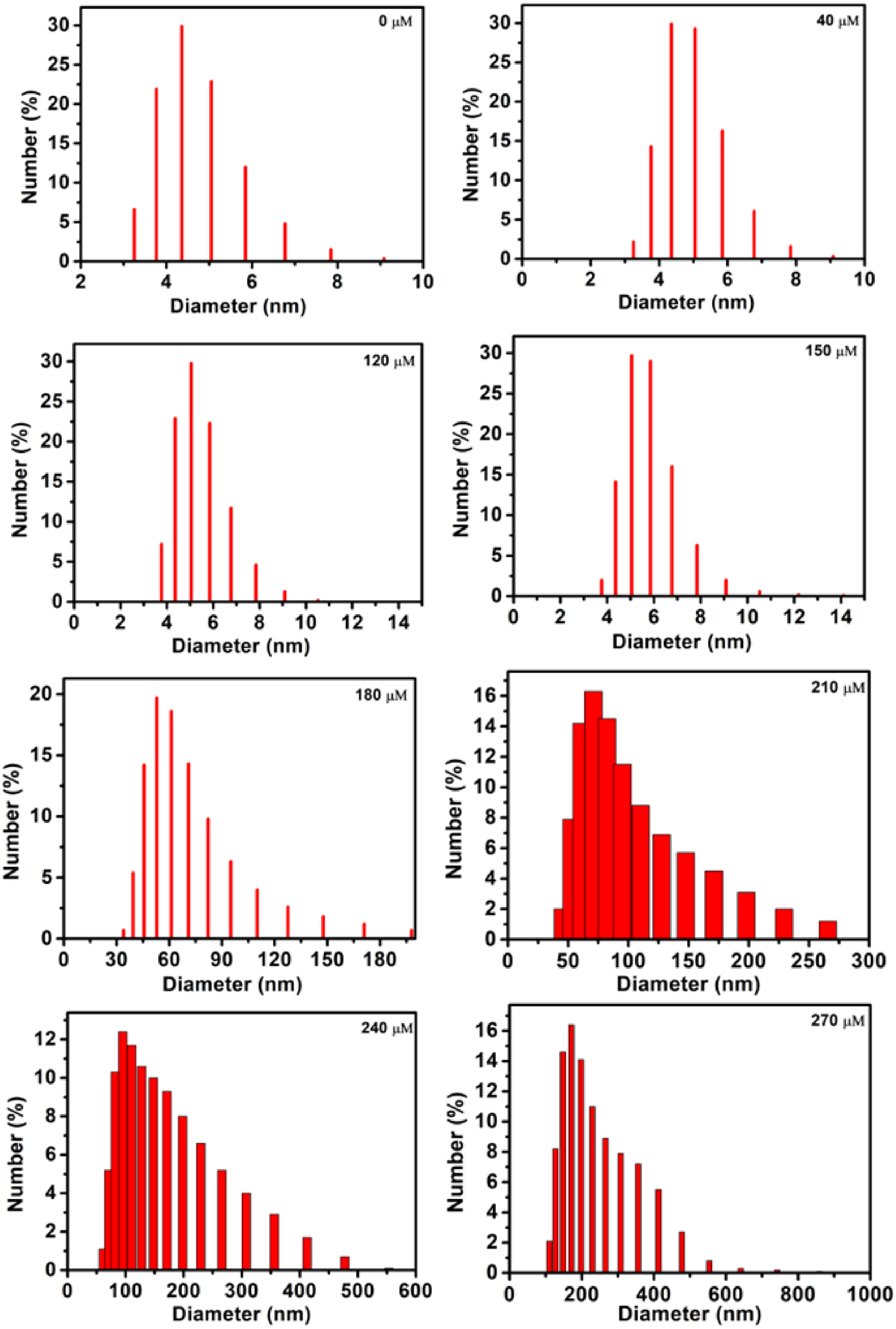

**SI Figure 5.** ESEM imaging of Fingolimod-HSA protein microsphere. [HSA] = 10 µM, [Fingolimod] = 410 µM.

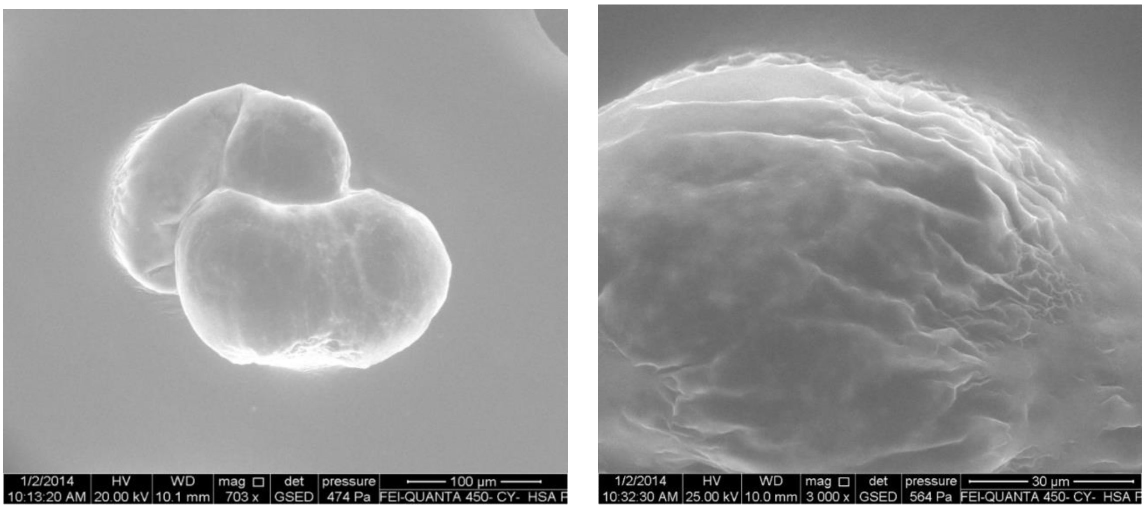


**SI Figure 6.** Rayleigh light scattering plot for the Fingolimod-HSA protein microsphere with variation in pH. [HSA] = 10 µM, [Fingolimod] = 410 µM.

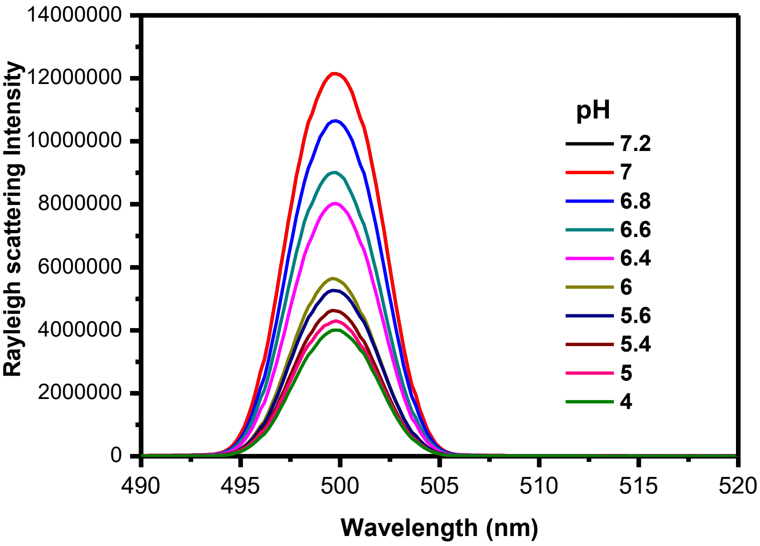

**SI Figure 7.** Multiple sequence alignment coverage for the isolated HSA Site-I construct (172–359). Colour indicates sequence identity to the query; the black line indicates the number of aligned sequences per position

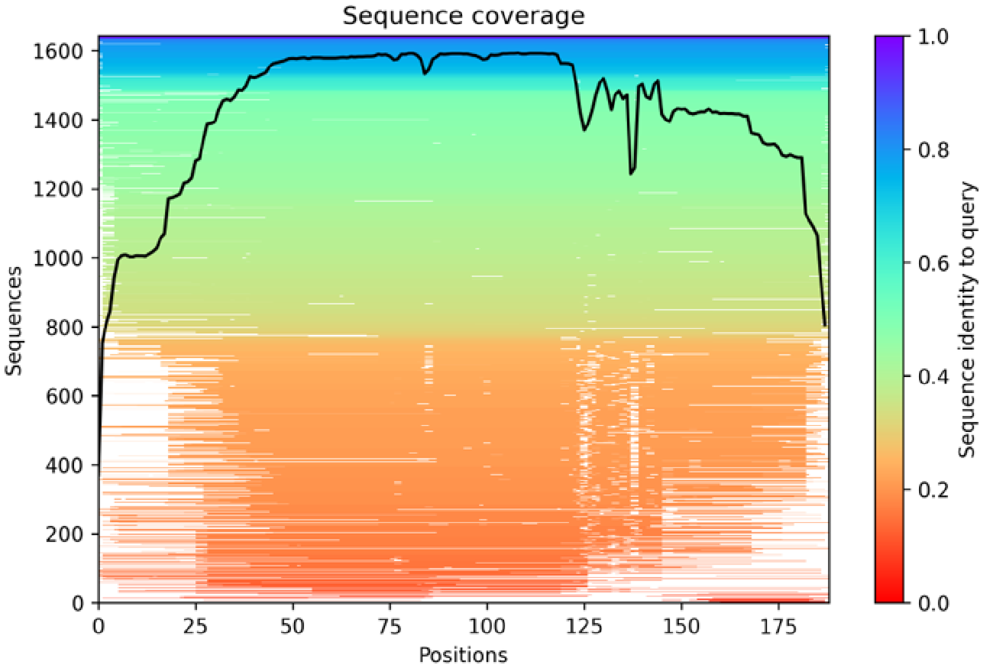


**SI Figure 8.** Predicted per-residue confidence (pLDDT) for the five AlphaFold2-ranked models (rank_1–rank_5) of the isolated Site-I construct.

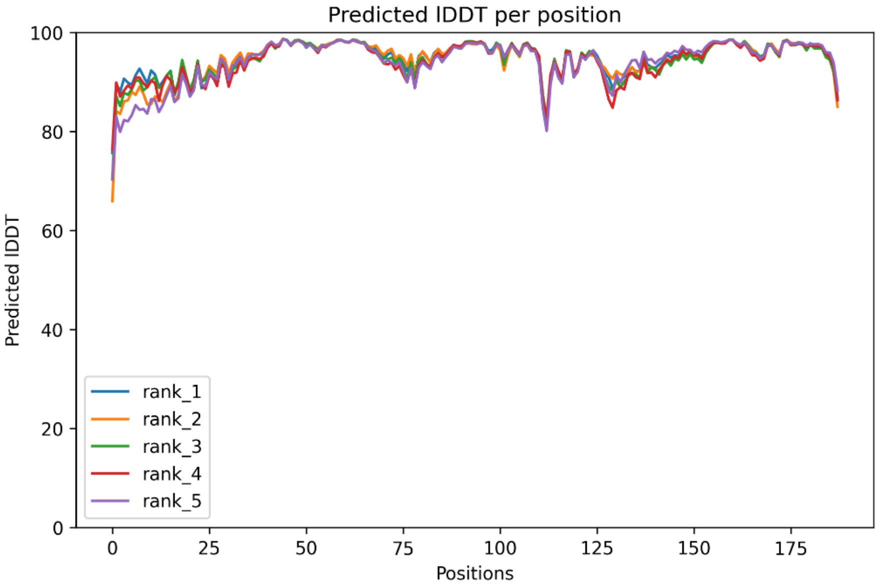

**SI Figure 9**. Predicted aligned error (PAE) matrices for the five AlphaFold2-ranked models (rank_1–rank_5) of the isolated Site-I construct.

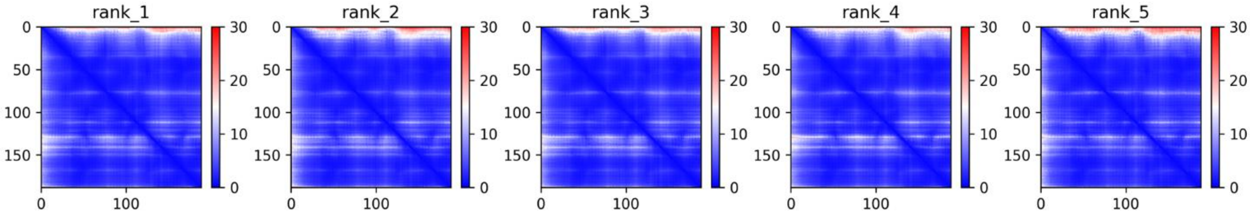
